# Missense and Truncating Variants in MEF2C-Related Disorder Show Loss of Function Rather Than Dominant-Negative Interference

**DOI:** 10.64898/2026.12.15.774441

**Authors:** Alain Greige, Testimony Ajibade, Ji-Sun Kim, Drew Moore, Shannon Green, Jennifer Cross, M. Elizabeth Ross, Karim Al Hasanieh, Kenyaria Noble, Stefano Berto, Zachary Grinspan, Christopher W. Cowan

## Abstract

MEF2C-related disorder is a severe neurodevelopmental condition with no approved disease-modifying therapies. Although generally attributed to haploinsufficiency, some missense and truncating variants produce mutant proteins that could potentially interfere with wild-type (WT) MEF2C. A dominant-negative mechanism was previously proposed for the L35P variant, raising concerns for therapies that increase endogenous *MEF2C* expression from both the WT and mutant alleles. Here, we analyzed standardized language and motor assessments from 34 individuals with *MEF2C* variants. Modeling age-equivalent scores showed no significant differences by variant class, with missense and truncating variants trending milder than deletions in some domains, rather than the greater severity that might be expected from dominant-negative effects. We then functionally characterized L35P and K68Nfs, a truncating variant identified in our cohort that produced a shortened protein *in vitro*. Using epitope-tagged constructs that distinguish mutant from WT protein, we found that both variants lacked detectable DNA binding but retained interaction with WT MEF2C. Despite this interaction, neither reduced WT protein abundance, DNA binding, or transcriptional activity. Corresponding knock-in mice showed less pronounced behavioral abnormalities than an established loss-of-function model, and cortical RNA sequencing revealed highly concordant transcriptional changes of similar magnitude across all three models. Together, these findings argue against the proposed dominant-negative effect of L35P and support reduced functional *MEF2C* dosage for the variants studied, strengthening the rationale for therapies that increase endogenous protein expression in individuals with missense and truncating variants, not only deletions. The clinical data also provide early quantitative developmental measurements to inform outcome selection in future trials.

## INTRODUCTION

Myocyte enhancer factor 2C (MEF2C)-related disorder (MIM: 613443) is a neurodevelopmental condition caused by heterozygous pathogenic variants in the *MEF2C* gene (HGNC:6996; MIM:600662). This disorder, commonly referred to as MEF2C haploinsufficiency syndrome (MCHS), is characterized by developmental delay, intellectual disability, absent or limited speech, hypotonia, motor dysfunction, strabismus, seizures, and autistic features^1–3^. No disease-modifying therapies are currently approved, and management is primarily supportive. While the majority of MCHS variants arise *de novo*, inherited and mosaic cases have also been reported^3,4^. Although the clinical features of MCHS have been described^2^, its developmental course and whether clinical outcomes differ across variant classes remain incompletely characterized.

*MEF2C* encodes a member of the MEF2 family of transcription factors and plays an essential role in brain development, maturation, and function^5–8^. Beyond the nervous system, MEF2C also contributes to immune regulation and cardiac development^9,10^. The highly conserved N-terminal MADS and MEF2 domains mediate DNA binding and dimerization, while other regions of the protein interact with cofactors to regulate transcription, activity-dependent functions, and nuclear localization^10–14^. In the brain,

*MEF2C* is expressed across multiple cell types and regions, contributing to neuronal differentiation, synaptic connectivity and function, and the regulation of neuronal and neuroimmune transcriptional programs^5–7,15–17^. Therefore, reduced MEF2C abundance or activity can significantly impact brain development, circuit function, and behavior.

Pathogenic changes in *MEF2C* include complete or partial gene deletions, frameshift and nonsense mutations, splice-site variants, missense substitutions, and changes in noncoding regulatory regions^4,18–20^. Notably, pathogenic missense variants predominantly cluster within the MADS and MEF2 domains, where amino acid substitutions may affect protein stability, DNA binding, or dimerization, all of which contribute to MEF2C function^11,16,21^. Furthermore, variants in noncoding regulatory regions can also reduce *MEF2C* expression and cause disease, indicating that pathogenic changes are not confined to the coding sequence^18,22^. Together, these observations suggest that different genetic alterations can disrupt *MEF2C* through distinct molecular mechanisms, resulting in overlapping, but not identical, clinical presentations. How these mechanisms relate to differences in clinical severity remains unclear.

Despite this genetic heterogeneity, MEF2C-related disorder is generally attributed to haploinsufficiency^18,19,23^, in which a single intact *MEF2C* allele does not provide sufficient functional protein to support typical development. This mechanism is consistent with large deletions and other variants that abolish protein production. However, some missense and truncating variants could produce altered proteins capable of interacting with WT MEF2C. Given that MEF2C functions as a dimer^8,11^, these mutant proteins could potentially disrupt WT-containing complexes and reduce MEF2C function beyond the loss of one functional allele. A prior study proposed such a dominant-negative mechanism for the L35P missense variant, reporting reduced WT MEF2C levels^21^. Distinguishing between these mechanisms is therefore important not only for understanding variant-specific disease effects, but also for therapeutic development. Strategies that increase endogenous *MEF2C* expression could increase both WT and mutant transcripts. If a protein-producing variant exerts a dominant-negative effect, increasing *MEF2C* expression alone may not be sufficient and could require concurrent selective suppression of the mutant transcript to achieve therapeutic benefit. Importantly, retained interaction with WT MEF2C does not, by itself, establish dominant-negative interference^24,25^.

Here, we combined clinical, molecular, behavioral, and transcriptomic approaches to examine how pathogenic *MEF2C* variants contribute to disease. We first modeled developmental performance across 34 individuals representing the major variant classes. We then functionally characterized two patient-associated variants: the missense variant L35P, for which dominant-negative activity had been proposed, and the truncating variant K68Nfs identified in our cohort. We examined mutant protein function and its effects on WT MEF2C, generated corresponding knock-in mouse models, and compared their cortical transcriptional changes with those of an established loss-of-function model. Although both variants retained the ability to interact with WT MEF2C, neither detectably interfered with WT function, and their mouse models showed highly concordant cortical transcriptional changes with the loss-of-function model. Together, these findings support reduced functional *MEF2C* dosage rather than dominant-negative interference for the variants studied, with implications for therapeutic strategies aimed at increasing endogenous *MEF2C* expression.

## MATERIALS AND METHODS

### Study participants and developmental assessments

Individuals with variants in *MEF2C* were enrolled through the MEF2C natural history study (Volare) at Weill Cornell Medicine in New York City. The present analysis included 34 individuals with standardized developmental assessments and encompassed missense, truncating, 5′UTR, and structural variants involving *MEF2C*. For reporting purposes, sequence variants with available nucleotide-level descriptions were verified using VariantValidator against the MANE Select transcript NM_002397.5 and protein NP_002388.2.

Developmental abilities were assessed using the Bayley Scales of Infant and Toddler Development, Fourth Edition^26^ and/or the Mullen Scales of Early Learning^27^. Both instruments assess overlapping developmental domains, including receptive and expressive language and fine and gross motor abilities, and are commonly used as clinical outcome assessments in neurodevelopmental disorders^28,29^. Age-equivalent (AE) scores were obtained for expressive language, receptive language, fine motor, and gross motor domains. For individuals with multiple assessments, only the most recent assessment was included in the primary analysis, with all available assessments shown in Figure S1.

The study was approved by the Weill Cornell Medicine Institutional Review Board (protocol 24-10028107). Written informed consent was obtained from participants or their legal guardians for study participation and use of de-identified clinical data.

### Developmental age-equivalent modeling

For each developmental domain, AE scores were summarized using the saturating function AE = *k*(1 − e^−age/*k*^), where *k* represents the model-estimated developmental ceiling approached with increasing chronological age. For the primary analysis, *k* was calculated for each individual using chronological age and the AE score at the most recent assessment, providing a model-derived index of developmental performance rather than a parameter fitted from longitudinal data. Curves corresponding to the 2.5^th^, 25^th^, 50^th^ (median), 75^th^, and 97.5^th^ percentiles of individual *k* values are presented in Figure 1C. The single duplication was plotted but excluded from percentile calculations (n=33) and variant-class comparisons.

**Figure 1.**
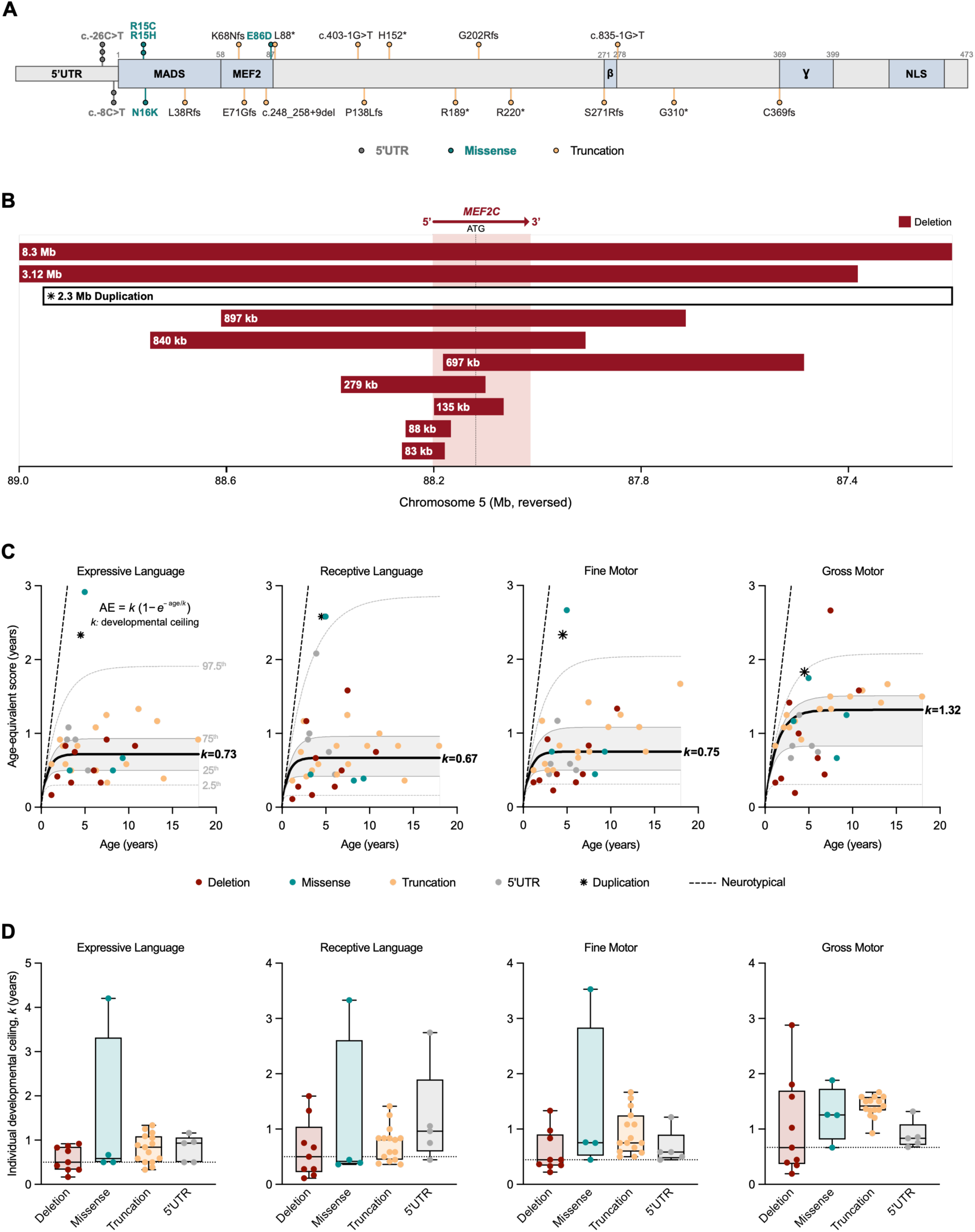
Developmental performance across *MEF2C* variant classes. (A) Schematic of the *MEF2C* transcript (NM_002397.5) showing the locations of missense, truncating, and 5′UTR variants identified across the cohort. (B) Structural variants involving the *MEF2C* locus, consisting primarily of deletions of varying sizes and a single 2.3 Mb duplication. (C) Age-equivalent (AE) scores for expressive language, receptive language, fine motor, and gross motor plotted against chronological age, with individual points colored by variant class. Curves show the 2.5^th^, 25^th^, 50^th^, 75^th^, and 97.5^th^ percentiles of individual *k* values from the saturating function AE = *k*(1 − e^−age/*k*^), with the median in black and the interquartile range shaded; the dashed line is the neurotypical reference (AE = age). (D) Individual *k* values grouped by variant class for each developmental domain, shown as box plots with medians and interquartile ranges and individual points overlaid; the dashed line marks the deletion median. The duplication (star) is plotted in (C), but is excluded from the percentile curves and from (D). Only the most recent assessment per individual is used here; Figure S1 shows all assessments with curves fitted by variant class. *Deletion, missense, truncating, and 5′UTR groups (n=9, 4, 15, and 5, respectively) were compared by Kruskal-Wallis tests with Dunn’s multiple-comparisons test against deletions. No Kruskal-Wallis test was significant, and no pairwise comparison remained significant after Holm correction across 12 comparisons. Full statistics are reported in Table S1*.

### Mouse models and animal husbandry

*Mef2c* ΔExon2 mice were generated as previously described^16^. L35P and K68Nfs knock-in mice were generated on a C57BL/6J background using CRISPR/Cas-mediated genome engineering to reproduce the corresponding patient-associated MEF2C protein products. Founder and F1 mice were identified by PCR and confirmed by Sanger sequencing. Detailed allele design, sequence modifications, and validation are provided in Figure S4 and the Supplemental Methods.

Heterozygous *Mef2c^+/ΔExon2^*, *Mef2c^+/L35P^*, and *Mef2c^+/K68Nfs^* mice were crossed with WT mice, and littermates from each line were used as controls. Mice were group housed with same-sex littermates (typically 2-5 animals per cage) under a 12-h light/dark cycle with food and water available *ad libitum*. Male and female mice were included unless otherwise indicated. Experimenters were blinded to genotype during behavioral testing and quantitative analyses. Sample sizes are reported in Table S1. All procedures were approved by the Medical University of South Carolina Institutional Animal Care and Use Committee (IACUC-2023-01643) and conducted in accordance with NIH guidelines. Detailed breeding, genotyping, and allele-validation procedures are provided in the Supplemental Methods.

### *MEF2C* constructs and cell culture

Human *MEF2C* cDNA (NM_002397.5) was used to generate WT and variant expression constructs. ΔExon2 (in-frame deletion of coding exon 2), L35P (c.104T>C) and K68Nfs (c.204_208del) sequences were synthesized by Genewiz and cloned into the CMV-driven pA1T7a expression vector. Variant constructs contained a C-terminal hemagglutinin (HA) tag, whereas WT MEF2C was generated with either a C-terminal HA or 3×FLAG tag to enable variant-specific and WT-specific detection in co-expression experiments. All constructs were confirmed by diagnostic restriction digest and Sanger sequencing. N2a cells were maintained in DMEM/F12 supplemented with 10% FBS and 1% penicillin-streptomycin at 37°C and 5% CO₂ and transfected using Lipofectamine LTX. Cells were collected 48 h after transfection unless otherwise indicated. Detailed cloning and cell culture procedures are provided in the Supplemental Methods.

### MEF2C functional assays

For electrophoretic mobility shift assays (EMSAs), N2a cells were lysed under non-denaturing conditions 48 h after transfection. Ten micrograms of total protein were incubated with an IRDye 700-labeled oligonucleotide containing a canonical MEF2 response element (MRE), resolved by native PAGE, and imaged using an Odyssey M imaging system (LI-COR). Shifted probe signal was quantified using Fiji. Additional experimental details and buffer compositions are provided in the Supplemental Methods.

MEF2-dependent transcriptional activity was assessed using an MRE-driven mCherry reporter. HA-tagged WT, ΔExon2, L35P, or K68Nfs MEF2C constructs were expressed with empty vector or co-expressed with HA-tagged WT MEF2C at a 1:1 plasmid ratio. In separate experiments designed to distinguish WT from mutant protein, 3×FLAG-tagged WT MEF2C was co-expressed with HA-tagged ΔExon2, L35P, or K68Nfs at 1:1 and, where indicated, 3:1 mutant-to-WT plasmid ratios. MEF2C protein abundance and mCherry expression were quantified by immunoblotting using Fiji and normalized as indicated in the corresponding figure legends. Total transfected plasmid DNA was held constant across conditions by adding empty vector.

For co-immunoprecipitation, N2a cells were co-transfected with 3×FLAG-tagged WT MEF2C and HA-tagged WT, ΔExon2, L35P, or K68Nfs MEF2C. Clarified lysates were incubated with anti-FLAG M2 affinity resin, and input and immunoprecipitated fractions were analyzed by immunoblotting with anti-FLAG and anti-HA antibodies. For all immunoblotting experiments, proteins were resolved by SDS-PAGE, transferred to PVDF membranes, detected using fluorescent secondary antibodies, and imaged on an Odyssey M system. Antibody information and detailed lysis and immunoblotting conditions are provided in the Supplemental Methods.

### Mouse tissue analyses and behavioral testing

For cortical protein analysis, tissue from adult mice was rapidly dissected and homogenized in SDS-containing lysis buffer. Equal amounts of protein were analyzed by immunoblotting for MEF2C and the appropriate loading control. For immunohistochemistry, brains were fixed overnight in 4% paraformaldehyde, cryoprotected in 30% sucrose, and sectioned coronally at 40 µm. Sections were labeled for MEF2C and imaged using a Leica STELLARIS 5 confocal microscope. Mean MEF2C fluorescence intensity per nucleus was quantified in the prefrontal and somatosensory cortices using Imaris v10.2.0 with identical acquisition and analysis settings across genotypes. Values were averaged across nuclei within each animal, so that each mouse contributed one value per region.

Male and female mice were tested between 8 and 12 weeks of age during the dark phase and were acclimated to handling and transport before testing. Each mutant line was compared with its respective WT littermates. Locomotor activity and jumping were measured for 60 min using infrared photobeam activity chambers (Med Associates). Elevated plus maze behavior was recorded for 5 min under approximately 120 lux illumination, and open field behavior was recorded for 10 min under approximately 30 lux illumination. Video-based assays were analyzed using ANY-maze software. Total ambulatory distance, jump counts, distance traveled, and approach/avoidance-related measures were quantified as indicated in the corresponding figures. Additional procedural details are provided in the Supplemental Methods.

### Bulk RNA sequencing and transcriptomic analysis

Cortical tissue was collected from adult male ΔExon2^Het^, L35P^Het^, and K68Nfs^Het^ mice and their respective WT littermates. Total RNA was isolated using the miRNeasy Mini Kit (Qiagen), and samples were submitted to Genewiz for library preparation and sequencing. Reads were aligned to the mouse reference genome (mm39) using STAR, and gene-level counts were generated with featureCounts. Analyses were restricted to protein-coding genes with ≥0.5 counts per million in all samples of at least one group. Counts were TMM-normalized and converted to log_2_ counts per million. Differential expression was assessed using limma-trend with two surrogate variables (SV1 and SV2, estimated with sva) included as covariates to account for unwanted variation, with each mutant line compared with its respective WT littermates. P values were adjusted using the Benjamini-Hochberg method, and genes with FDR < 0.05 and |log_2_FC| > 0.3 were considered differentially expressed. Pairwise transcriptional similarity was assessed using Pearson correlation, directional concordance, and orthogonal regression of log_2_ fold changes, with 95% confidence intervals estimated by bootstrap resampling of genes. Robustness was assessed using all expressed genes, threshold-free rank-rank hypergeometric overlap analysis (RRHO2), and a pooled-WT sensitivity analysis. Additional details are provided in the Supplemental Methods.

### Statistical analysis

Statistical analyses were performed using GraphPad Prism (version 11.1.0) and R (version 4.6.1). Data are presented as mean ± SEM, all tests were two-sided unless otherwise indicated, and P < 0.05 was considered significant. The test used, sample sizes, and the definition of n for each experiment are given in the figure legends and Table S1.

Individual *k* values were compared across variant classes using the Kruskal-Wallis test, followed by Dunn’s test against deletions with Holm correction across twelve comparisons. Associations with age at assessment were assessed using Spearman correlation, and age-adjusted comparisons were performed as reported in Table S1.

Offspring genotype distributions were compared with the expected 1:1 ratio by χ² goodness-of-fit test. Cell-based assays were analyzed by one-way ANOVA with Tukey’s multiple comparisons test, or Welch’s ANOVA with Dunnett’s T3 test when Brown-Forsythe and Bartlett tests indicated unequal variances; conditions without detectable signal were excluded, and n refers to independently transfected wells pooled across experiments. Mouse measures were compared with WT littermates by unpaired t tests, with Welch’s correction when an F test indicated unequal variances, and immunofluorescence was analyzed per animal for each brain region. One outlier in ambulatory distance was identified by Grubbs’ test (α = 0.05) and excluded.

## RESULTS

### Developmental profiles across *MEF2C* variant classes

To assess developmental performance in MEF2C-related disorder and examine whether severity differed across variant classes, we evaluated standardized developmental assessments from 34 individuals with *MEF2C* variants enrolled in an ongoing natural history study (NCT07413211). The cohort included a broad range of sequence and structural variants across the *MEF2C* locus (Figures 1A and 1B). The largest subgroup consisted of truncating variants (n=15), including frameshift, nonsense, and splice-site variants distributed throughout the coding region (Figure 1A). Missense variants (n=4) clustered within the highly conserved MADS and MEF2 domains, consistent with previous reports from our group and others showing enrichment of pathogenic missense variants in these functional domains^4,16,21^. The cohort also included five individuals with 5′UTR variants at two recurrent positions, c.-26C>T and c.-8C>T. Structural variants varied in size and consisted primarily of deletions (n=9), along with one 2.3 Mb duplication of uncertain significance comprising four different protein-coding genes: *RASA1*, *CCNH*, *TMEM161B*, and *MEF2C*. Overall, the cohort represented variants predicted to disrupt *MEF2C* through altered translation, amino acid substitution, protein truncation, or altered gene dosage.

We analyzed age-equivalent (AE) scores from Bayley and Mullen assessments across four developmental domains: expressive language, receptive language, fine motor, and gross motor. AE scores provide an estimate of the developmental age at which a given level of performance is typically observed. For example, a 5-year-old child who can sit independently once placed in a sitting position, but cannot transition to sitting from lying down, may have a gross motor AE of approximately 6 months, or 0.5 years. Because AE scores remained low even among older individuals with MEF2C-related disorder, suggesting marked developmental slowing relative to neurotypical peers, we used a saturating function to summarize the relationship between chronological age and developmental performance. The function was AE = *k*(1 − e^−age/*k*^), where *k* represents the estimated developmental ceiling approached over time. For each individual, we calculated *k* using their chronological age and AE score at the most recent assessment. Higher *k* values indicate better estimated developmental performance at a given age, whereas lower values reflect greater impairment. Importantly, these estimates are based on the assumed model and should not be interpreted as demonstrating that individuals reach fixed developmental plateaus or stop acquiring skills. For participants with multiple assessments, only the most recent was used for the primary analysis, with all available assessments shown in Figure S1.

We first examined developmental performance across the cohort (Figure 1C). Across all four domains, AE scores remained well below the neurotypical reference, even among older individuals, consistent with marked developmental slowing. To illustrate the variability across participants, we plotted curves corresponding to the 2.5^th^, 25^th^, 75^th^, and 97.5^th^ percentiles of individual *k* values, with the median (50^th^ percentile) highlighted. The single duplication was excluded from percentile calculations (n=33), but remained plotted in Figure 1C. Median *k* values were 0.73 years for expressive language, 0.67 for receptive language, 0.75 for fine motor, and 1.32 for gross motor. Although developmental performance varied across individuals, there was overlap among different classes with no clear separation by variant type.

We next compared individual *k* values to determine whether developmental performance differed across these groups (Figure 1D). No significant differences were detected across variant classes in any domain, even after accounting for age at assessment (Table S1). Truncating variants showed higher median *k* values than deletions across all four domains, while missense variants showed higher medians in expressive language, fine motor, and gross motor. Receptive language was the exception for missense variants, with a slightly lower median than deletions (0.42 vs 0.50 years). None of the pairwise differences remained significant after Holm correction across all 12 comparisons.

Overall, missense and truncating variants did not show a pattern of greater estimated developmental impairment than deletions, but instead showed trends toward better performance in several domains. This pattern does not suggest the excess severity that might accompany dominant-negative interference, although clinical severity alone cannot distinguish the underlying molecular mechanisms. We therefore directly examined the L35P missense variant, for which dominant-negative activity had been proposed, and the K68Nfs truncating variant identified in our cohort.

### L35P and K68Nfs impair DNA binding but retain interaction with WT MEF2C

MEF2C regulates gene expression by forming homo- and heterodimers and binding to MEF2 response elements on genomic DNA^11,30^. These functions are mediated by the MADS domain, spanning residues 1 to 57, and the MEF2 domain, spanning residues 58 to 86, both of which are partly encoded within coding exon 2 (Figures 1A and 2A). In our previous work^16^, we modeled *MEF2C* loss of function through an in-frame deletion of exon 2, resulting in a shorter protein lacking a large portion of these functional domains. However, because this deletion has not been reported in patients, we focused on two patient-associated variants located within these domains, L35P and K68Nfs*8 (Figure 2A). The L35P variant (c.104T>C; p.Leu35Pro) is a missense mutation in the MADS domain that replaces leucine with proline at residue 35 and produces a full-length MEF2C mutant protein. The K68Nfs*8 variant (c.204_208del; p.Lys68Asnfs*8) is a five-nucleotide deletion within the MEF2 domain that causes a frameshift, replacing lysine 68 with asparagine and introducing a premature stop codon seven residues later. This variant, hereafter referred to as K68Nfs, is predicted to produce a truncated protein (Figure 2A).

**Figure 2.**
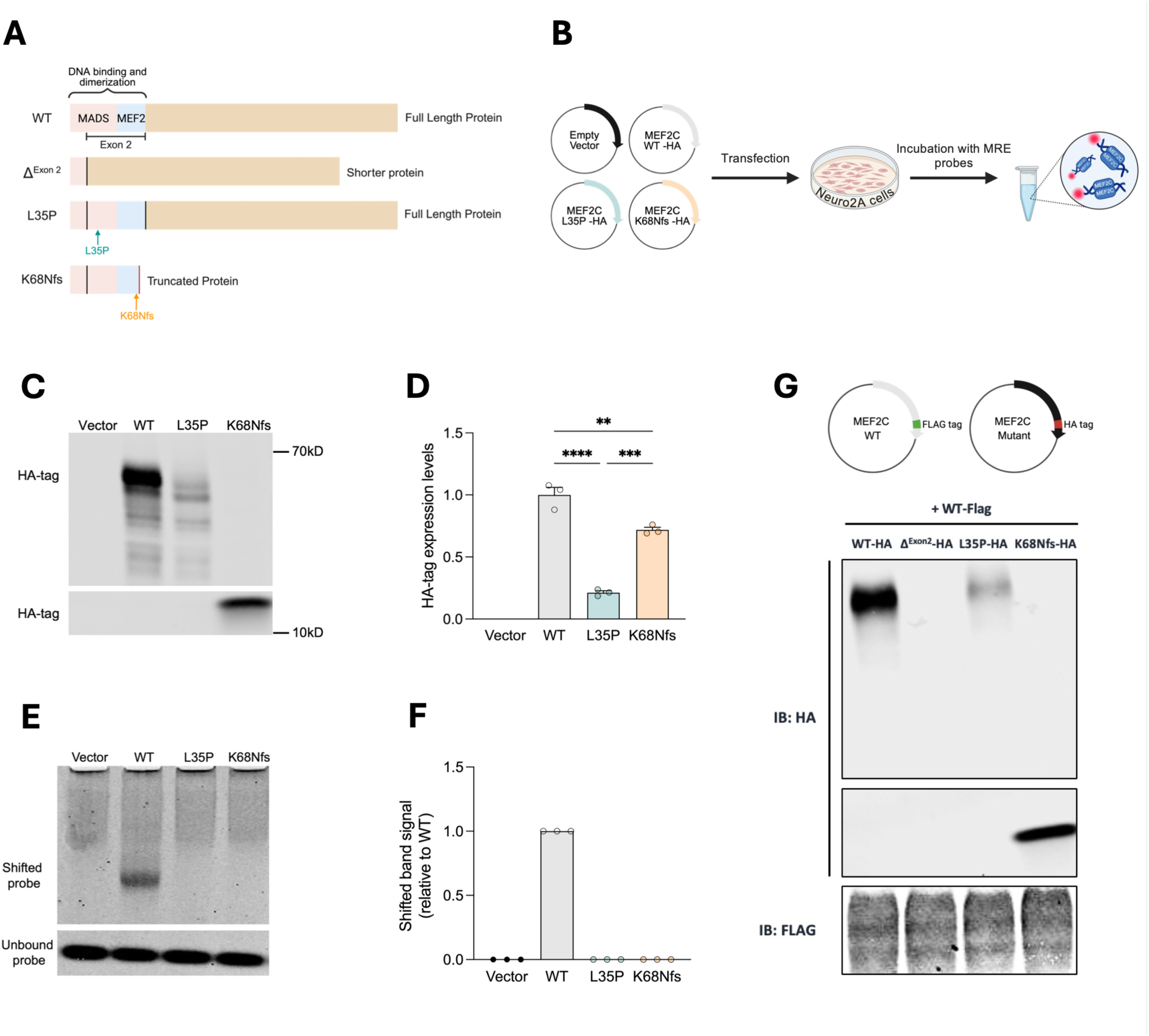
Patient-associated *MEF2C* variants L35P and K68Nfs impair DNA binding while retaining the ability to interact with WT MEF2C. (A) Schematic of MEF2C domain organization and corresponding protein products for WT, ΔExon2, L35P, and K68Nfs. (B) Experimental design for analysis of MEF2C protein expression and DNA binding. N2a cells were transfected with HA-tagged WT, L35P, or K68Nfs MEF2C constructs, and lysates were analyzed by immunoblotting or electrophoretic mobility shift assay (EMSA) using a fluorescently labeled MEF2 response element (MRE) DNA probe. (C, D) Representative immunoblot and quantification of HA-tagged MEF2C protein levels. (E, F) Representative EMSA and quantification of WT, L35P, and K68Nfs MEF2C binding to the MRE probe. (G) Co-immunoprecipitation of FLAG-tagged WT MEF2C with HA-tagged WT, ΔExon2, L35P, or K68Nfs MEF2C. Created in BioRender. Greige, A. (2026) https://BioRender.com/5ixhbqb *Data are shown as mean ± SEM. Statistical significance was determined by one-way ANOVA, with Tukey’s multiple comparisons test (D), excluding vector, which had no detectable signal. **P < 0.01, ***P < 0.001, ****P < 0.0001*.

To determine the functional consequences of these variants, Neuro-2a (N2a) cells, which lack detectable endogenous *Mef2c* expression, were transfected with hemagglutinin (HA)-tagged human WT MEF2C, L35P, or K68Nfs constructs (Figure 2B). At 48 h after transfection, western blot analysis showed robust expression of full-length WT MEF2C, whereas L35P showed a marked reduction in protein level (Figure 2C). K68Nfs produced a prominent truncated band slightly above 10 kDa, consistent with its predicted molecular weight of 9.69 kDa. Quantification showed significantly lower protein levels for both variants compared with WT, with a much greater reduction observed for L35P (Figure 2D), consistent with a prior report^21^. These findings indicate that both disease-associated variants reduce MEF2C protein abundance, with the L35P substitution likely affecting protein stability.

We next assessed MEF2C DNA binding activity using an electrophoretic mobility shift assay (EMSA). N2a lysates from each condition were incubated with a fluorescently labeled MEF2 response element (MRE) DNA probe containing the canonical MEF2 binding sequence (Figure 2B). WT MEF2C produced a discrete shifted band in the non-denaturing polyacrylamide gel, confirming its ability to bind DNA. In contrast, neither L35P nor K68Nfs produced a detectable shift, indicating that both variants lacked DNA binding when expressed alone (Figures 2E and 2F).

We then examined whether the mutant proteins retained the ability to interact with WT MEF2C. N2a cells were co-transfected with FLAG-tagged WT MEF2C together with HA-tagged WT or mutant MEF2C vectors (Figure S2A). We also included MEF2C ΔExon2 as a negative control because it lacks the domains required for dimerization^11,16^. WT MEF2C was immunoprecipitated using anti-FLAG M2 beads, and associated HA-tagged proteins were detected by western blot. As expected, WT MEF2C-HA co-precipitated with WT MEF2C-FLAG, whereas MEF2C ΔExon2-HA did not co-immunoprecipitate with WT MEF2C-FLAG, although it was detected in input lysates (Figures 2G and S2B). In contrast, both L35P and K68Nfs co-immunoprecipitated with WT MEF2C. Thus, despite their reduced abundance and impaired DNA binding, both variants retained the ability to interact with WT MEF2C.

### L35P and K68Nfs do not detectably interfere with WT MEF2C function

Although both L35P and K68Nfs retained the ability to interact with WT MEF2C, this alone does not establish dominant-negative interference. We therefore asked whether either variant could affect WT MEF2C function or stability. To test this, we co-transfected WT and mutant constructs at a 1:1 plasmid ratio to approximate the relative allelic contribution expected in the heterozygous state and assessed DNA binding. Consistent with the results in Figure 2F, neither disease-associated variant nor the ΔExon2 mutant bound MRE-containing DNA (Figure 3A). However, when co-expressed with WT MEF2C, none of the mutants altered the amount of shifted MRE DNA relative to WT MEF2C expressed with vector alone, indicating that L35P, K68Nfs, and ΔExon2 did not interfere with WT MEF2C DNA binding. Because EMSA measures DNA binding *in vitro* and may not fully capture transcriptional effects within intact cells, we next assessed MEF2-dependent transcription using an MRE-mCherry reporter in N2a cells (Figure 3B). None of the three mutants alone produced reporter activity above basal levels, whereas WT MEF2C produced an approximately 2.3-fold increase. Co-expression of WT MEF2C with any of the mutants did not reduce MEF2-dependent transcriptional activity, as would be expected if they exerted a dominant-negative effect. In fact, reporter activity was modestly increased in some conditions, but these differences were not statistically significant (Table S1). Together, these findings provide no evidence that the mutants interfere with WT MEF2C function under these conditions.

**Figure 3.**
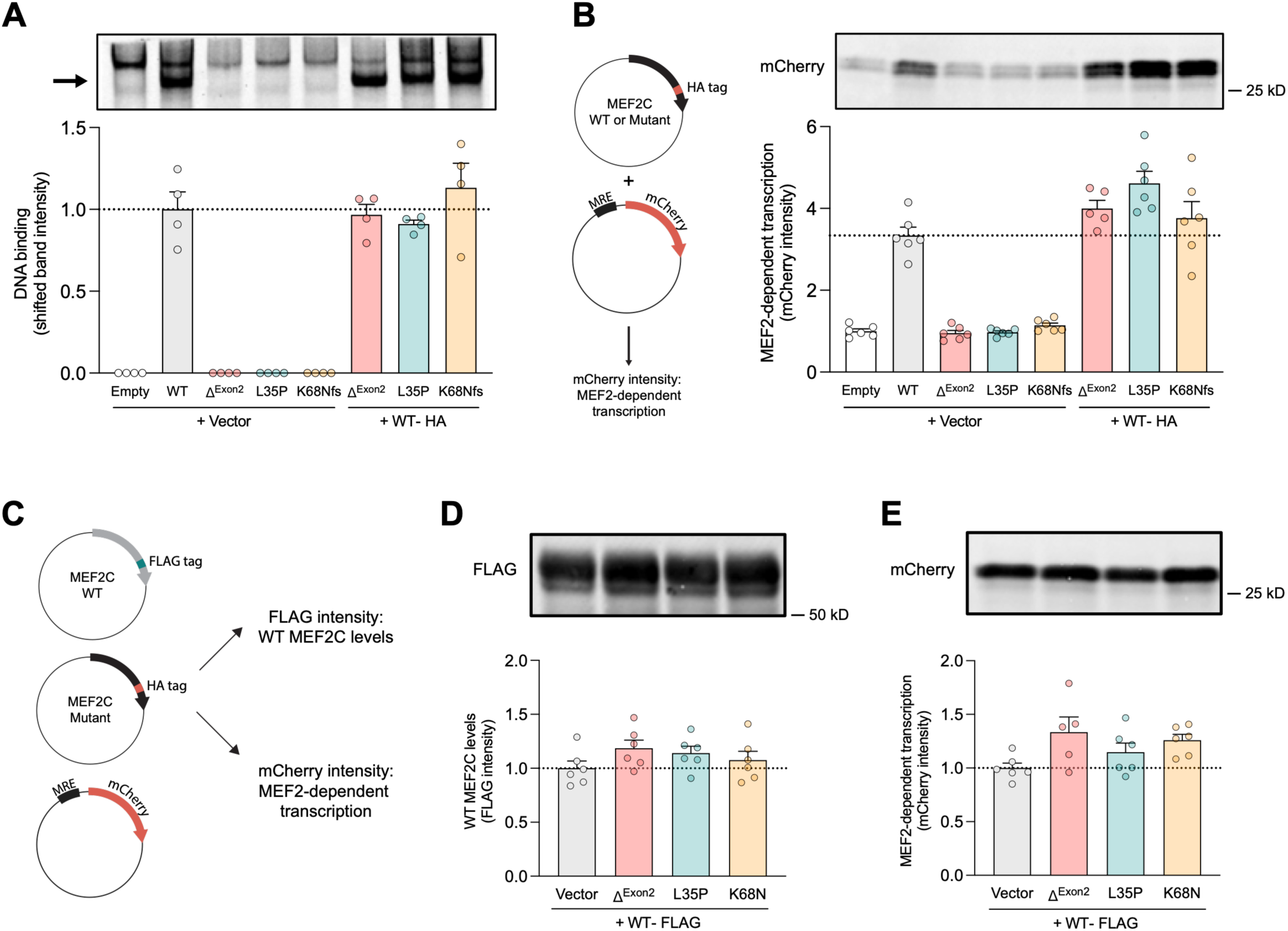
MEF2C L35P and K68Nfs do not detectably exert dominant-negative effects on WT MEF2C. (A) EMSA of WT, ΔExon2, L35P, and K68Nfs MEF2C expressed with empty vector or co-expressed with WT MEF2C at a 1:1 plasmid ratio. In (A) and (B), all MEF2C constructs were HA-tagged. (B) Experimental design and quantification of MRE-driven mCherry reporter activity using the same transfection conditions as in (A), relative to empty vector. (C) Experimental design for separate analysis of WT MEF2C protein abundance and transcriptional activity using FLAG-tagged WT MEF2C co-expressed with HA-tagged ΔExon2, L35P, K68Nfs or empty vector at a 1:1 plasmid ratio. (D, E) Representative immunoblots and quantification of FLAG-tagged WT MEF2C protein levels (D) and mCherry expression as a measure of MEF2-dependent transcriptional activity (E). Created in BioRender. Greige, A. (2026) https://BioRender.com/5ixhbqb *Data are shown as mean ± SEM. One-way ANOVA with Tukey’s multiple comparisons test (A, D, E) or Welch’s ANOVA with Dunnett’s T3 test (B, unequal SDs); WT MEF2C co-expressed with each mutant showed no significant differences compared to WT MEF2C with vector. Conditions without detectable signal were excluded*.

A prior report proposed that L35P may exert a dominant-negative effect by reducing WT MEF2C levels^21^. Because the FLAG- and HA-tagged constructs allow WT and mutant protein to be measured separately, we examined WT MEF2C protein abundance directly. At a 1:1 mutant-to-WT plasmid ratio, none of the mutants reduced FLAG-tagged WT MEF2C levels (Figures 3C and 3D) or MRE-dependent mCherry reporter activity (Figure 3E). We then repeated both assays at a 3:1 mutant-to-WT ratio to increase the relative amount of mutant construct (Figure S3A). Even at this higher ratio, neither variant reduced WT protein abundance or reporter activity (Figures S3B and S3C, Table S1). Together with the DNA-binding results, these findings do not support a dominant-negative interference by L35P or K68Nfs under the conditions tested.

### Patient-associated heterozygous knock-in mice show more limited behavioral phenotypes than ΔExon2^Het^ mice

To further characterize the functional consequences of these variants *in vivo*, we generated knock-in mouse lines carrying the L35P missense and K68Nfs frameshift variants (Figure 4). Because the human and mouse nucleotide sequences differ slightly, each *Mef2c* allele was designed to produce a protein product corresponding to that predicted for the human variant (Figure S4). We first examined the inheritance patterns of these variants in offspring from crosses between heterozygous and WT mice. Both lines showed significantly fewer heterozygous offspring than the 50% predicted by Mendelian inheritance, with *Mef2c^+/L35P^* (L35P^Het^) accounting for 39% of the progeny and *Mef2c^+/K68Nfs^* (K68Nfs^Het^) producing 32%, consistent with reduced viability of heterozygous offspring (Figures 4A and 4B). This was similar to the sub-Mendelian frequency (∼34%) of *Mef2c^+/ΔExon2^* (ΔExon2^Het^) offspring our group previously reported^16^, suggesting that these *Mef2c* mutant alleles may result in embryonic or early postnatal lethality for a subset of the heterozygous mutants on the C57BL/6J background.

**Figure 4.**
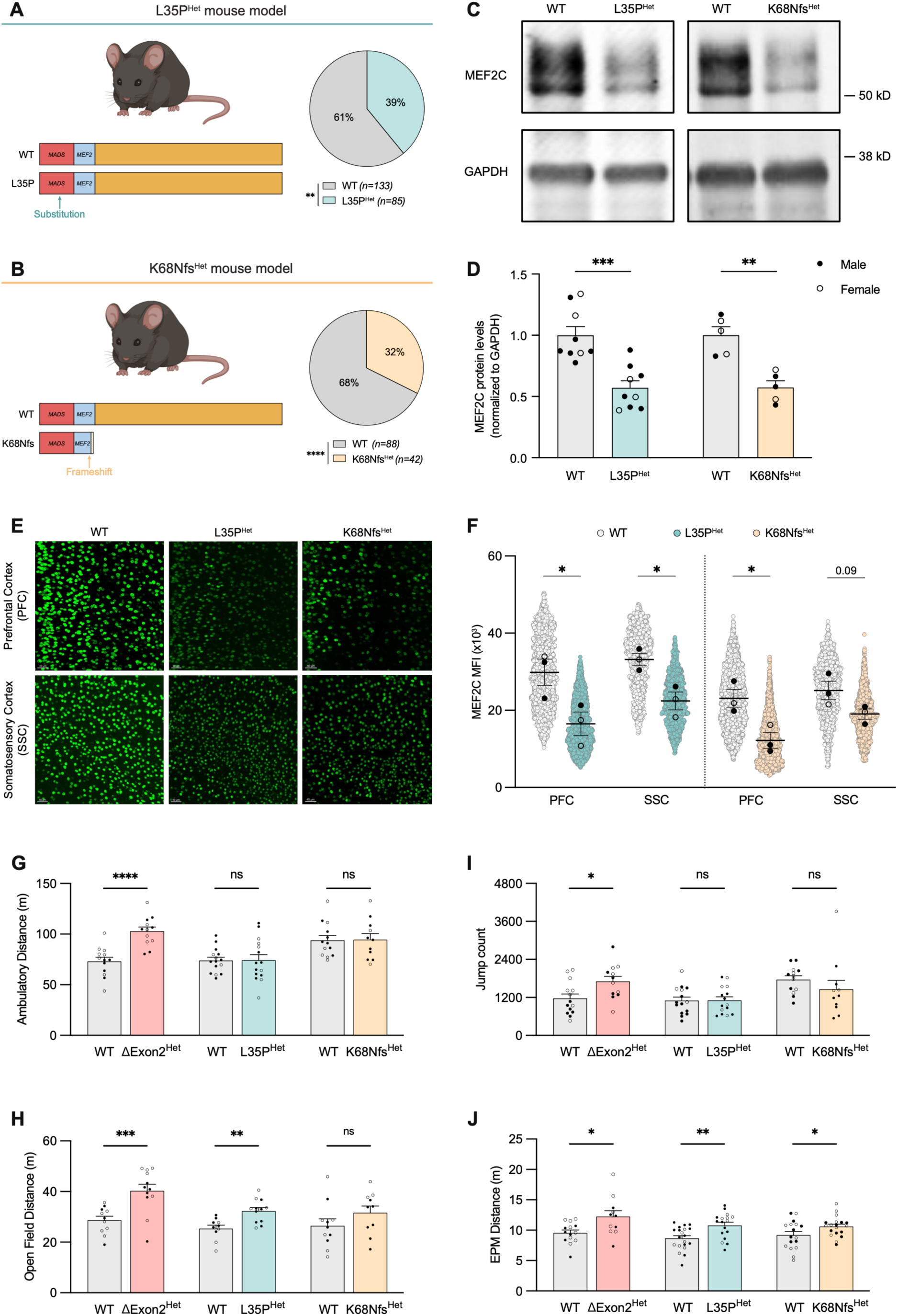
Heterozygous *Mef2c* L35P and K68Nfs knock-in mice show reduced MEF2C abundance and less pronounced behavioral phenotypes. (A, B) Schematics of the L35P^Het^ (A) and K68Nfs^Het^ (B) knock-in mice and offspring genotype distributions from heterozygous × WT crosses. (C, D) Representative immunoblots and quantification of cortical MEF2C protein levels normalized to GAPDH in adult L35P^Het^ and K68Nfs^Het^ mice and their respective WT littermates. Filled and open circles indicate male and female mice, respectively. (E, F) Representative MEF2C immunofluorescence images and quantification of mean fluorescence intensity per nucleus in the prefrontal cortex (PFC) and somatosensory cortex (SSC) of WT, L35P^Het^, and K68Nfs^Het^ mice; large symbols show per-animal means, small symbols individual nuclei. L35P: WT, n=3 (2M, 1F); L35P^Het^, n=3 (1M, 2F); K68Nfs: WT, n=3 (2M, 1F); K68Nfs^Het^, n=3 (2M, 1F); scale bars: 40 µm. (G-J) Behavioral measures including ambulatory distance (G), distance traveled in the open field (H), jump count (I), and distance traveled in the elevated plus maze (EPM; J) in ΔExon2^Het^, L35P^Het^, and K68Nfs^Het^ mice and their respective WT littermates. Created in BioRender. Greige, A. (2026) https://BioRender.com/5ixhbqb *Data are shown as mean ± SEM. Offspring genotype distributions were compared with a 1:1 ratio using a χ² goodness-of-fit test. All other comparisons used unpaired two-tailed t tests against WT littermates, with Welch’s correction where variances differed. One ΔExon2 WT outlier was excluded from (G) using Grubbs’ test. *P < 0.05, **P < 0.01, ***P < 0.001, ****P < 0.0001, ns, not significant*.

Western blotting of cortical lysates from adult heterozygous mice showed a ∼43% reduction in full-length MEF2C protein in both L35P^Het^ and K68Nfs^Het^ mice (Figures 4C and 4D). In the K68Nfs model, the antibody recognizes a C-terminal epitope and therefore does not detect the predicted truncated product (∼10 kDa). We therefore cannot distinguish a stable protein fragment from potential nonsense-mediated decay of the mutant transcript. In contrast, the L35P protein co-migrates with WT MEF2C and is detectable with the anti-MEF2C antibody. The reduction in full-length MEF2C in L35P^Het^ cortical lysates is consistent with the reduced L35P abundance observed *in vitro* (Figure 2C) and the prior report of L35P instability in mice^21^. Consistent with the immunoblotting, quantitative immunofluorescence showed decreased MEF2C immunoreactivity per nucleus in both the prefrontal and somatosensory cortices, although the decrease in the somatosensory cortex of K68Nfs^Het^ mice did not reach significance (Figures 4E and 4F).

We previously reported that ΔExon2^Het^ mice exhibit MCHS-related phenotypes, including hyperactivity and increased jumping^16^. To determine whether the patient-associated variants recapitulate these features, we evaluated L35P^Het^ and K68Nfs^Het^ mice and their respective WT littermates across a behavioral test battery alongside ΔExon2^Het^ mice as an established loss-of-function comparator (Figures 4G to 4J). In the dark locomotor chamber, ΔExon2^Het^ mice showed increased ambulatory distance and jump counts, whereas neither L35P^Het^ nor K68Nfs^Het^ mice differed from their respective WT littermates in either measure (Figures 4G and 4I). In the dimly lit open field (OF) assay, locomotor activity was significantly increased in ΔExon2^Het^ and L35P^Het^ mice, while K68Nfs^Het^ mice showed a smaller, non-significant increase (Figure 4H). In the bright elevated plus maze (EPM), all three mutant lines traveled greater distances (Figure 4J). However, none differed from its WT littermates in approach/avoidance-related measures, including time spent in the open or closed arms of the EPM (Figures S5A and S5B). Together, these findings indicate that L35P^Het^ and K68Nfs^Het^ mice show more limited and context-dependent behavioral abnormalities than ΔExon2^Het^ mice.

### L35P^Het^, K68Nfs^Het^, and ΔExon2^Het^ mice converge on a shared cortical transcriptional program

To complement the behavioral analyses, we performed bulk RNA sequencing of cortical tissue from adult male ΔExon2^Het^, L35P^Het^, and K68Nfs^Het^ mice and their WT littermates. Principal component analysis separated WT samples from the mutant groups, while L35P^Het^ and K68Nfs^Het^ clustered closely together and ΔExon2^Het^ formed a more distinct cluster (Figure 5A). However, WT samples also showed some separation by line, with the ΔExon2 WT littermates shifted in the same direction along PC1, suggesting that part of this separation may reflect line- or litter-specific differences rather than genotype alone. Therefore, for the primary analysis, each mutant line was compared with its own WT littermates. We also repeated the analysis using all six WT littermates pooled as a common reference to determine if the results were sensitive to the choice of WT comparison. Overall, the two patient-associated variants showed similar cortical transcriptional profiles.

**Figure 5.**
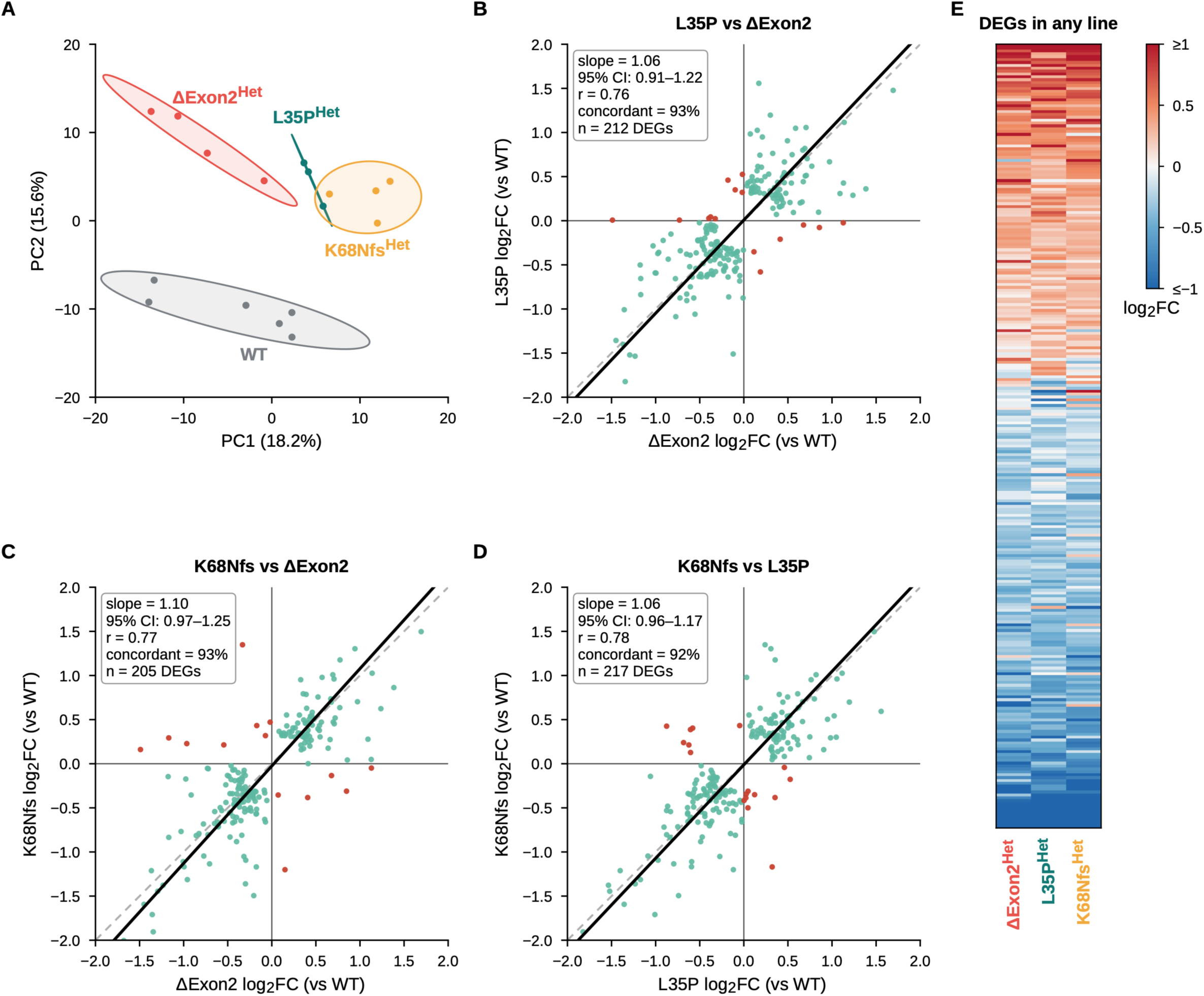
L35P^Het^ and K68Nfs^Het^ show highly concordant cortical transcriptional changes of similar magnitude to ΔExon2^Het^. (A) Principal component analysis of cortical bulk RNA-seq from adult male ΔExon2^Het^, L35P^Het^, and K68Nfs^Het^ mice and WT littermates. Ellipses represent 2 standard deviations around the mean of each group. (B-D) Pairwise comparisons of log_2_ fold changes relative to their respective WT littermates for the union of differentially expressed genes (DEGs) identified in either genotype: ΔExon2^Het^ and L35P^Het^ (B), ΔExon2^Het^ and K68Nfs^Het^ (C), and L35P^Het^ and K68Nfs^Het^ (D). Teal and red points indicate concordant and discordant changes, respectively. Solid black lines indicate orthogonal regressions (slopes shown with 95% confidence intervals from resampling genes), and dashed lines indicate the line of identity (slope = 1). (E) Heatmap of log2 fold changes relative to respective WT littermates for DEGs in any line. *Differential expression was assessed using limma-trend with two surrogate variables as covariates and Benjamini-Hochberg correction; DEGs were defined as FDR < 0.05 and |log2FC| > 0.3. n=4 ΔExon2^Het^, 3 L35P^Het^, and 4 K68Nfs^Het^ mice, and 2 WT littermates per line*.

To determine whether the transcriptional changes produced by L35P^Het^ and K68Nfs^Het^ are consistent with *MEF2C* loss of function, we compared the differentially expressed genes (DEGs) for L35P^Het^ (132) and K68Nfs^Het^ (142) with DEGs for ΔExon2^Het^ (121). For each comparison, we examined the union of DEGs identified in either genotype and plotted their fold changes against one another. We then fit an orthogonal regression line to each comparison and used two complementary measures to compare the transcriptional responses. Directional concordance was calculated as the percentage of genes that changed in the same direction in both genotypes, while the regression slope was used to compare the magnitude of these changes. A slope near 1 would indicate transcriptional effects of similar magnitude, whereas a slope considerably below or above 1 would indicate smaller or larger changes, respectively. L35P^Het^ and K68Nfs^Het^ showed 93% directional concordance with ΔExon2^Het^, with regression slopes of 1.06 and 1.10, respectively (Figures 5B and 5C; Table S2). Thus, both patient-associated variants largely recapitulated the direction and magnitude of the transcriptional changes observed in ΔExon2^Het^ mice. Direct comparison of L35P^Het^ and K68Nfs^Het^ further showed 92% concordance and a slope of 1.06 (Figure 5D). Across all three pairwise comparisons, the 95% confidence intervals for the regression slopes included 1, and most DEGs in any line (86%) changed in the same direction in all three lines (Figure 5E), consistent with transcriptional changes of similar magnitude and direction across the mutant lines.

Slopes remained close to 1 when the analysis was extended to all expressed genes (Figures S6A-S6C), and a threshold-free rank-rank hypergeometric overlap analysis (RRHO2) showed overlap only for genes changed in the same direction (Figures S6D-S6F). Importantly, the same overall pattern was observed when all six WT littermates were pooled as a common reference (Figures S6G-S6I), indicating that the similarity between the mutant transcriptional profiles was not dependent on whether line-matched or pooled WT controls were used. Taken together, these findings show that L35P^Het^ and K68Nfs^Het^ converge with ΔExon2^Het^ on a shared cortical transcriptional program, with a similar overall magnitude of change.

## DISCUSSION

An important question for *MEF2C*-targeted therapeutic development is whether protein-producing variants interfere with the remaining WT MEF2C. Here, we found that L35P and K68Nfs retained the ability to interact with WT MEF2C, but did not interfere with its function. Together with our clinical and *in vivo* findings, these results support reduced functional *MEF2C* dosage, rather than dominant-negative interference, as the primary mechanism for the variants studied.

Previous studies have described severe developmental delay, intellectual disability, and limited language acquisition in individuals with MCHS^1,2^, but genotype-phenotype relationships and the developmental course of the disorder remain incompletely characterized. Our findings extend these observations by comparing developmental abilities across individuals of different ages and variant classes. Using individual *k* values derived from a saturating model, we found overlap in developmental performance across variant classes. Missense and truncating variants showed trends toward better estimated performance than deletions in several domains, although no significant differences were detected, including after accounting for age at assessment. Importantly, these model-derived estimates should not be interpreted as demonstrating true developmental plateaus or individual developmental trajectories, since most individuals were assessed at only one time point. Among those with repeated assessments, several showed modest gains over time (Figure S1), although the limited longitudinal data do not allow us to draw conclusions about developmental trajectories. The small sample sizes, particularly in the missense group, also limit definitive genotype-phenotype conclusions. Although the observed pattern does not suggest the greater severity that might accompany dominant-negative effects, clinical severity alone cannot distinguish between molecular mechanisms.

Our functional studies provide more direct evidence that L35P and K68Nfs impair MEF2C function rather than acting through a dominant-negative mechanism. Consistent with previous work from our group showing that several patient-associated variants within the MADS/MEF2 domains disrupt DNA binding without impairing WT MEF2C function^16^, both variants lacked detectable DNA binding and transcriptional activity when expressed alone. However, both retained the ability to interact with WT MEF2C, raising the possibility that they may preserve some residual function within WT-containing complexes or through MEF2C activities not captured by these assays. This distinction is particularly relevant for L35P, as a prior study reported reduced stability of the mutant protein and proposed that it acts as a dominant-negative by indirectly reducing WT MEF2C abundance^21^. While our findings are consistent with reduced L35P protein abundance, neither L35P nor K68Nfs reduced WT MEF2C protein levels, DNA binding, or transcriptional activity. Increasing the mutant-to-WT plasmid ratio to 3:1 similarly did not reveal interference with WT protein abundance or transcriptional activity. Thus, the ability of these variants to interact with WT MEF2C was not sufficient to produce detectable dominant-negative effects^24,25^. These observations suggest that pathogenic variants affecting the MADS/MEF2 region may commonly reduce intrinsic MEF2C function without necessarily interfering with WT MEF2C.

The *in vivo* results further support this interpretation. Both patient-associated knock-in models showed more limited, context-dependent behavioral phenotypes than ΔExon2^Het^ loss-of-function mice, and cortical RNA-seq showed highly concordant transcriptional changes of similar magnitude across all three models. Although WT littermates showed some line-specific differences in baseline behavior and cortical gene expression, the genotype-associated transcriptional changes were highly similar. This convergence at the transcriptional level is consistent with a shared loss-of-function mechanism. Variations in clinical severity may instead reflect the amount of functional MEF2C produced, residual activity, developmental compensation, genetic background, or other variant-specific effects.

From a therapeutic standpoint, our results do not provide evidence that L35P or K68Nfs are dominant-negative alleles that would benefit from targeted reduction of the mutant allele. This is particularly relevant to approaches that increase expression from both mutant and non-mutant alleles, where a dominant-negative mutant could otherwise limit the benefit of higher WT MEF2C levels. Although not tested directly in a therapeutic context, the lack of detectable interference with WT MEF2C, even at a 3:1 mutant-to-WT ratio, suggests that increasing expression of these variants alongside the WT allele may not substantially compromise its function.

While our findings here support the conclusion that MEF2C-related disorder is predominantly caused by reduced protein function, several limitations should be considered. Our developmental analysis was based largely on cross-sectional data rather than a uniformly longitudinal cohort, and the small sample sizes, particularly in the missense group, limit definitive genotype-phenotype conclusions. Larger studies with repeated assessments will be important for determining if the observed trends reflect meaningful differences in developmental performance and clinical severity. Interpretation of variant-class differences is also limited by the variable size of the structural deletions, some of which encompass genes beyond *MEF2C* and may contribute to the lower estimates observed in certain individuals. Our functional studies focused on two representative variants, and dominant-negative or other mechanisms may still occur with different ones. In addition, overexpression assays may not fully reproduce endogenous protein levels or the cellular context in which MEF2C normally functions. Bulk cortical RNA sequencing may also obscure cell-type-specific effects, and because each line was compared with a small number of littermate controls, subtle differences in the magnitude of transcriptional changes between the models cannot be excluded. A further limitation of the *in vivo* comparison is that the ΔExon2 allele produces an in-frame protein and could theoretically exert effects beyond simple loss of function. However, the highly concordant transcriptional changes of similar magnitude across ΔExon2^Het^, L35P^Het^, and K68Nfs^Het^ mice, which were consistent across fold-change thresholds and whether line-matched or pooled WT controls were used, argue against a substantially distinct transcriptional program in the ΔExon2^Het^ model. Thus, while subtle or cell-type-specific effects cannot be excluded, our findings support the use of ΔExon2 as a loss-of-function reference. Future studies in physiologically relevant models will be important for determining how differences in protein abundance, residual function, variant-specific effects, and genetic background contribute to disease severity.

Taken together, our findings support haploinsufficiency as the primary disease mechanism for the variants studied. The developmental data showed no significant differences in developmental performance across variant classes, and the functional studies argue against dominant-negative interference by L35P and K68Nfs. Importantly, these findings provide a mechanistic rationale for therapeutic approaches aimed at increasing endogenous *MEF2C* expression, while emphasizing the need to establish whether this mechanism extends across variant classes. Moreover, the standardized clinical assessments provide quantitative developmental measures that may help inform outcome selection in future trials.

## Supporting information

Supplemental Table S1. Statistical Analyses

Supplemental Table S2. Differential Gene Expression Results

## DATA AVAILABILITY

Bulk RNA-sequencing data generated in this study have been deposited in the NCBI Gene Expression Omnibus under accession GSE353743 and will be publicly available as of the date of publication. Analysis code is available at https://github.com/BioinformaticsMUSC/Greige_etal_MEF2C_mutants. De-identified participant-level clinical data may be available from the corresponding authors upon reasonable request and subject to applicable consent, institutional review board, and privacy restrictions. Other data supporting the findings are available within the article and supplemental information.

## ACKNOWLEDGMENTS

The authors thank Caroline Limbaker, Luke Petit, and Kev Delgado of the CNDD Mouse Behavioral Phenotyping Core for their assistance with behavioral testing. We also acknowledge the MUSC Transgenic & Genome Editing Core for generating the patient-associated mouse lines and the CNDD Genomics and Bioinformatics Core for their technical support and expertise.

We also thank Natalie Wayland, Amelia Stone, Natasha Basma, Hardi Thummar, Aida Osis, Dr. Tyler Demes, Dr. Dara Jones, and Dr. Hannah Sykes for their contributions to the MEF2C natural history study. We also thank Dr. Isra Bhatty and Mr. James Kelly for their contributions to study design and participant recruitment. Most importantly, we are deeply grateful to the individuals with MEF2C-related disorder and their families for their participation, generosity, and continued support of this research.

## AUTHOR CONTRIBUTIONS

Conceptualization: Z.G., C.W.C., A.G., T.A.; Investigation: A.G., T.A., S.G., K.N., K.A.H., Z.G., J.C., M.E.R., J.S.K.; Formal analysis: A.G., D.M., S.B.; Visualization: A.G., D.M.; Supervision: C.W.C., Z.G.; Funding acquisition: C.W.C., Z.G.; Writing - original draft: A.G., T.A., C.W.C.; Writing - review & editing: A.G., T.A., C.W.C., Z.G., J.S.K.

All authors reviewed and approved the final manuscript.

## ETHICS DECLARATION

The human participant study was approved by the Weill Cornell Medicine Institutional Review Board (protocol 24-10028107). Written informed consent was obtained from all participants or their legal guardians as required by the IRB. Clinical data used in this study were de-identified.

All animal experiments were approved by the Medical University of South Carolina Institutional Animal Care and Use Committee (IACUC-2023-01643) and conducted in accordance with NIH guidelines.

## SUPPLEMENTAL INFORMATION

Supplemental information includes Supplemental Methods, Figures S1-S6, Table S1 (statistical analyses), and Table S2 (differential gene expression results). Tables S1 and S2 are provided as separate Excel files.

## DECLARATION OF AI AND AI-ASSISTED TECHNOLOGIES IN THE WRITING PROCESS

During the preparation of this manuscript, the authors used ChatGPT and Claude to assist with language editing and readability. Claude was also used to cross-check statistical test selection and reported values against GraphPad Prism results. The authors reviewed and edited the output as needed, performed all analyses and final verification, and take full responsibility for the content of the published article.

