## Supplemental Information for "Missense and Truncating Variants in MEF2C-Related Disorder Show Loss of Function Rather Than Dominant-Negative Interference"

#### Contents


Supplemental Figures S1-S6

Table S1. Statistical analyses (separate Excel file)

Table S2. Differential expression results (separate Excel file)

Supplemental Methods

Supplemental References

### Supplemental Figures

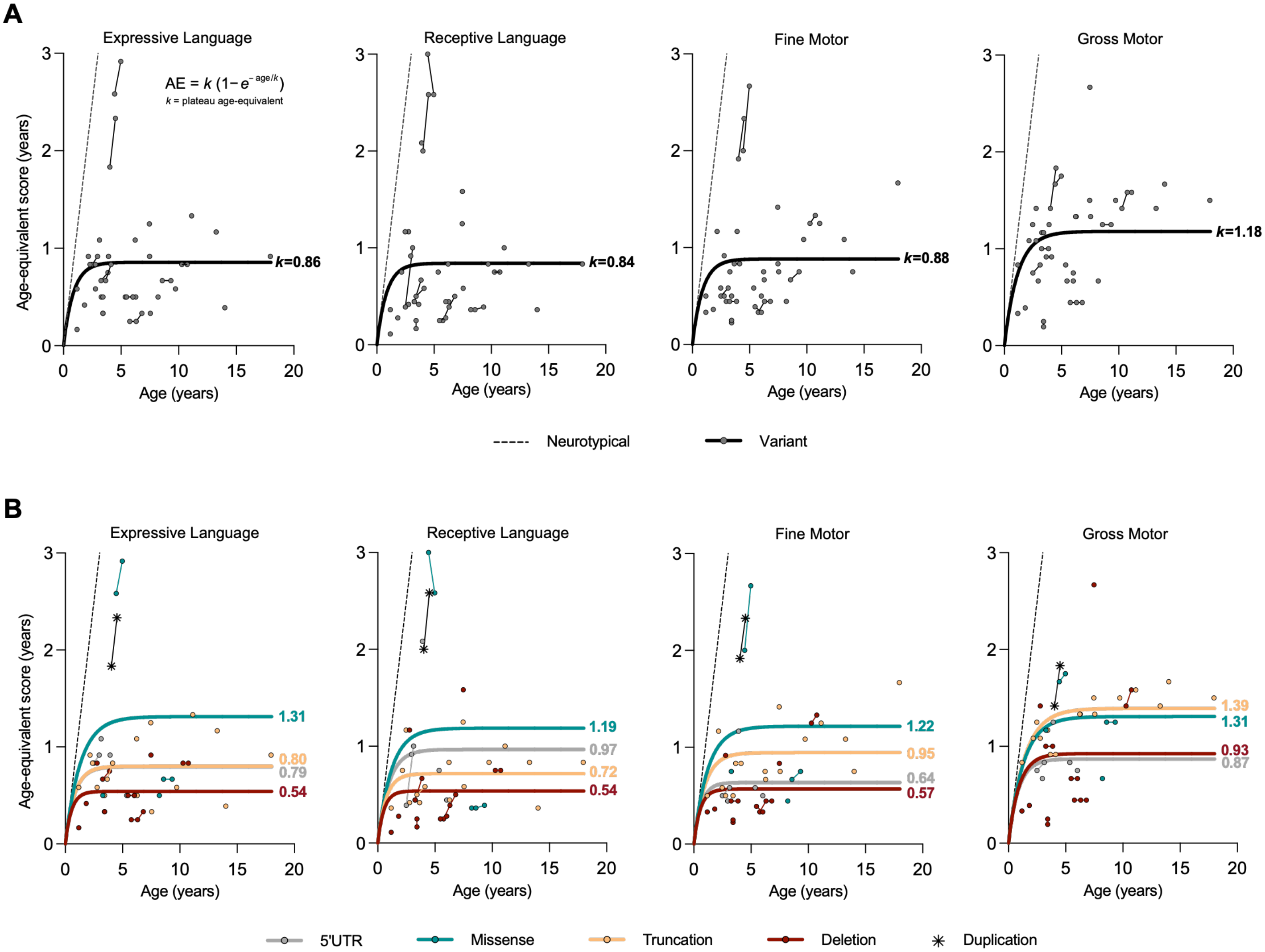



**Figure S1. Developmental profiles in MEF2C-related disorder, including repeated assessments.** **(A)** Age-equivalent (AE) scores for expressive language, receptive language, fine motor, and gross motor across the full cohort. **(B)** AE scores and fitted curves by variant class. All available assessments are shown, with repeated assessments from the same individual connected by lines.

*Unlike Figure 1, which calculates an individual k from the most recent assessment, the curves here are fitted to all assessments within each class, providing one descriptive k estimate per class. These estimates were not statistically compared because repeated assessments are not independent and are unevenly distributed across classes. 9 of 34 individuals had assessments at different ages, with the interval between first and last assessment ranging from 0.48 to 1.05 years (median 0.56), and one additional individual was assessed using both the Mullen and Bayley on the same day. The limited follow-up does not allow individual developmental trajectories to be determined.*

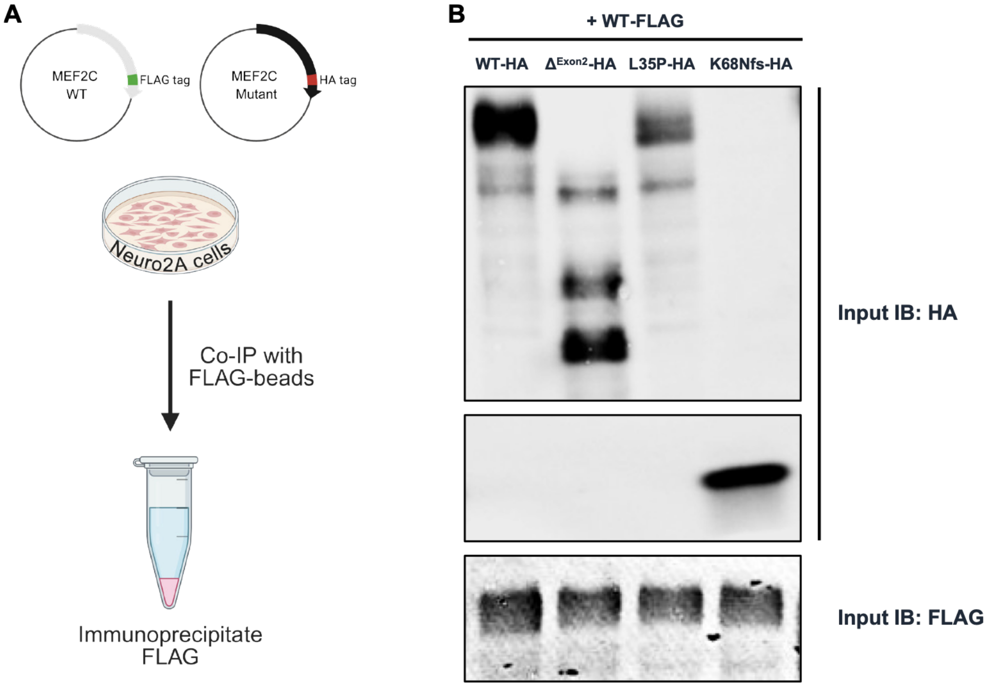


**Figure S2. Co-immunoprecipitation design and input controls for MEF2C variants. (A)** Experimental design showing FLAG-tagged WT MEF2C co-expressed with HA-tagged WT, ΔExon2, L35P, or K68Nfs MEF2C in N2a cells. **(B)** HA and FLAG immunoblots of input lysates showing expression of the indicated constructs. The corresponding co-immunoprecipitation results are shown in Figure 2G. Created in BioRender. Greige, A. (2026) https://BioRender.com/5ixhbqb

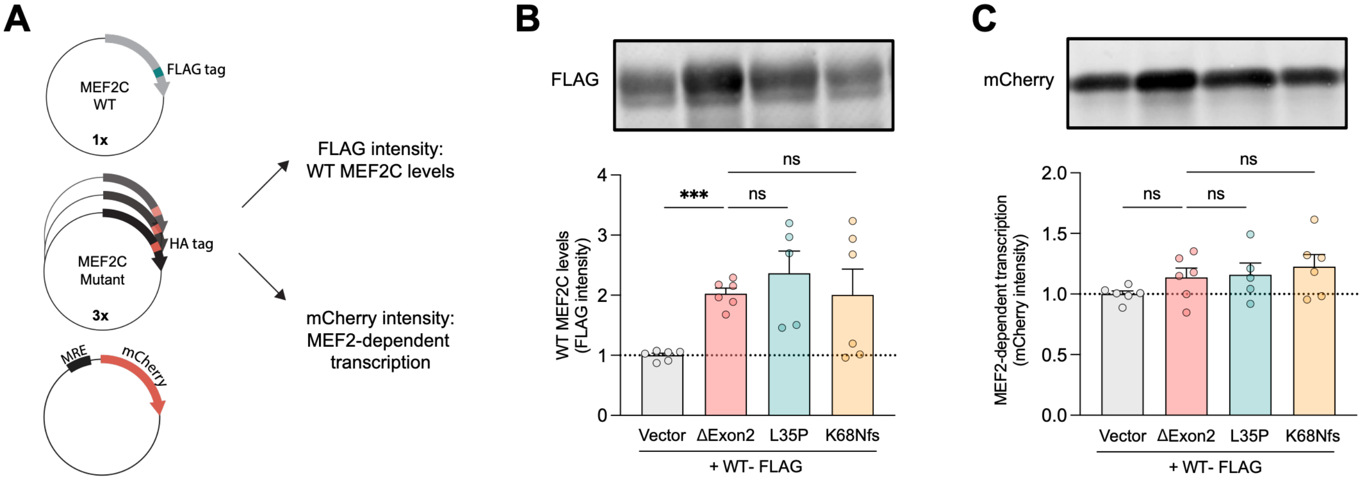



**Figure S3. Increasing the mutant-to-WT plasmid ratio does not reveal a dominant-negative effect of L35P or K68Nfs.** **(A)** Experimental design showing FLAG-tagged WT MEF2C co-expressed with HA-tagged ΔExon2, L35P, K68Nfs or empty vector at a 3:1 mutant-to-WT plasmid ratio, together with the MRE-driven mCherry reporter. **(B)** Representative immunoblot and quantification of FLAG-tagged WT MEF2C protein levels, normalized to the vector condition within each experiment. **(C)** Representative immunoblot and quantification of MRE-driven mCherry expression as a measure of MEF2-dependent transcriptional activity. Created in BioRender. Greige, A. (2026) https://BioRender.com/5ixhbqb

*Data are shown as mean ± SEM. n=5-6 independently transfected wells across 2 experiments. (B) Welch’s ANOVA with Dunnett’s T3 multiple comparisons test, used because group standard deviations differed. (C) One-way ANOVA with Tukey’s multiple comparisons test; no significant differences were detected.* $***P < 0.001$*; ns, not significant.*

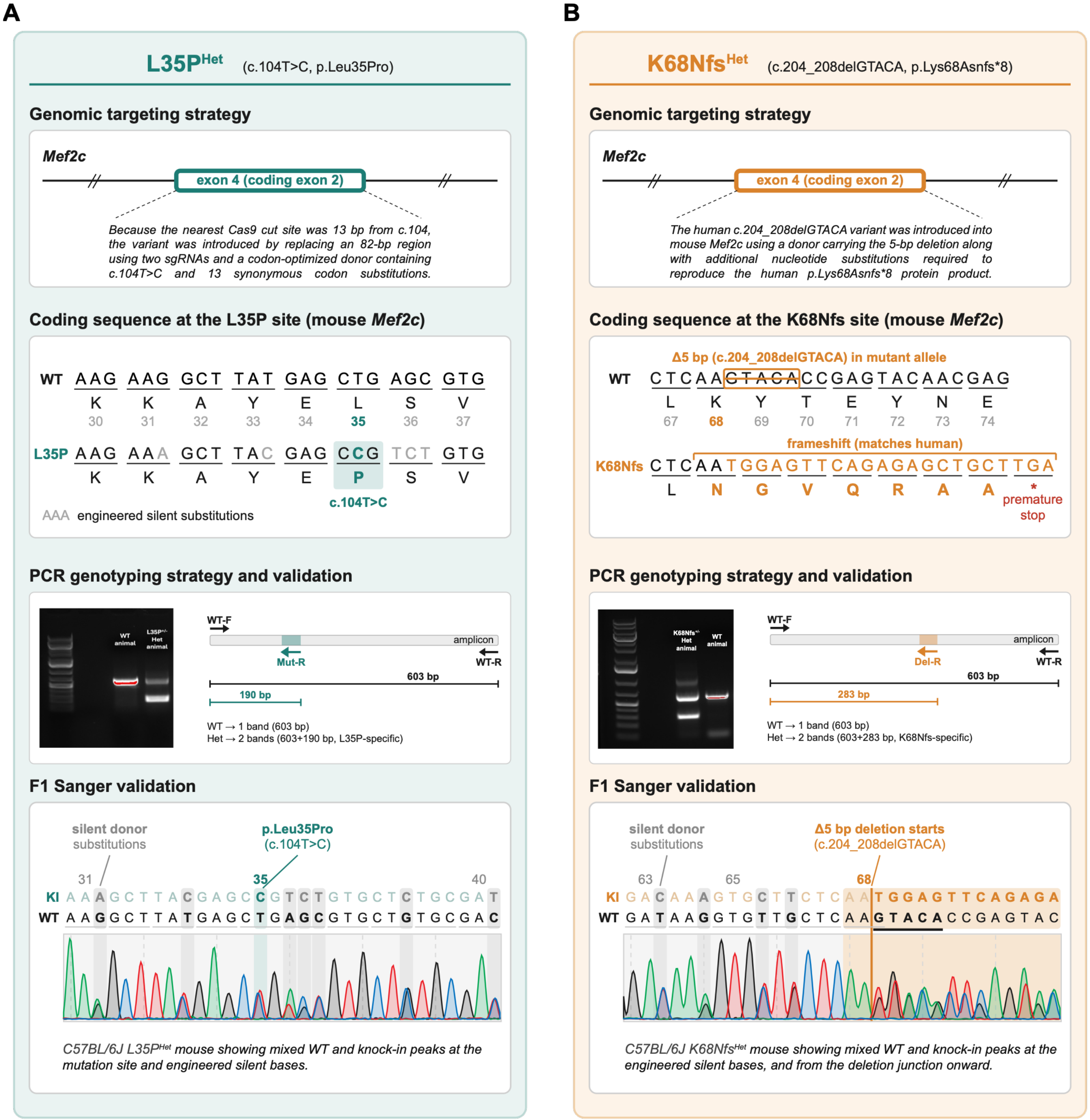


**Figure S4. Generation and validation of L35P and K68Nfs knock-in mouse lines. (A-B)** Targeting strategies, coding sequence changes, PCR genotyping, and F1 Sanger sequencing validation of the L35P and K68Nfs knock-in lines. The engineered alleles reproduce the corresponding human p.Leu35Pro and p.Lys68Asnfs*8 protein changes. Silent donor substitutions were introduced as indicated. For K68Nfs, additional nucleotide substitutions were made so that the mouse frameshift encodes the corresponding human truncated protein. Numbers below the coding sequences and above the Sanger traces indicate amino acid positions unless otherwise noted. *KI, knock-in; WT, wild type; Het, heterozygous.*

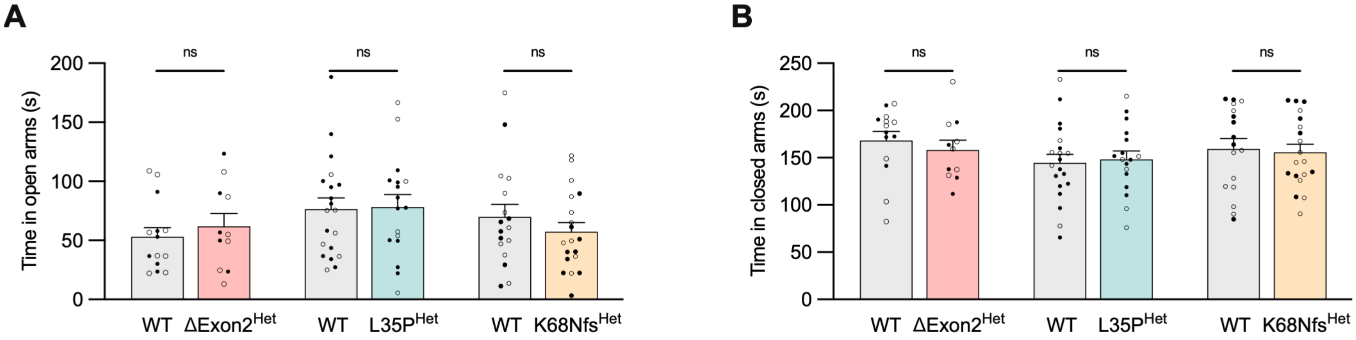


**Figure S5. Additional behavioral characterization of *Mef2c* variant mice. (A, B)** Time spent in the open (A) and closed (B) arms of the elevated plus maze by $\Delta Exon2^{Het}$, $L35P^{Het}$, and $K68Nfs^{Het}$ mice and their respective WT littermates. Filled circles indicate males and open circles indicate females.

*Data are shown as mean ± SEM. Genotypes were compared with their respective WT littermates using independent two-tailed t tests; no significant differences were detected.*

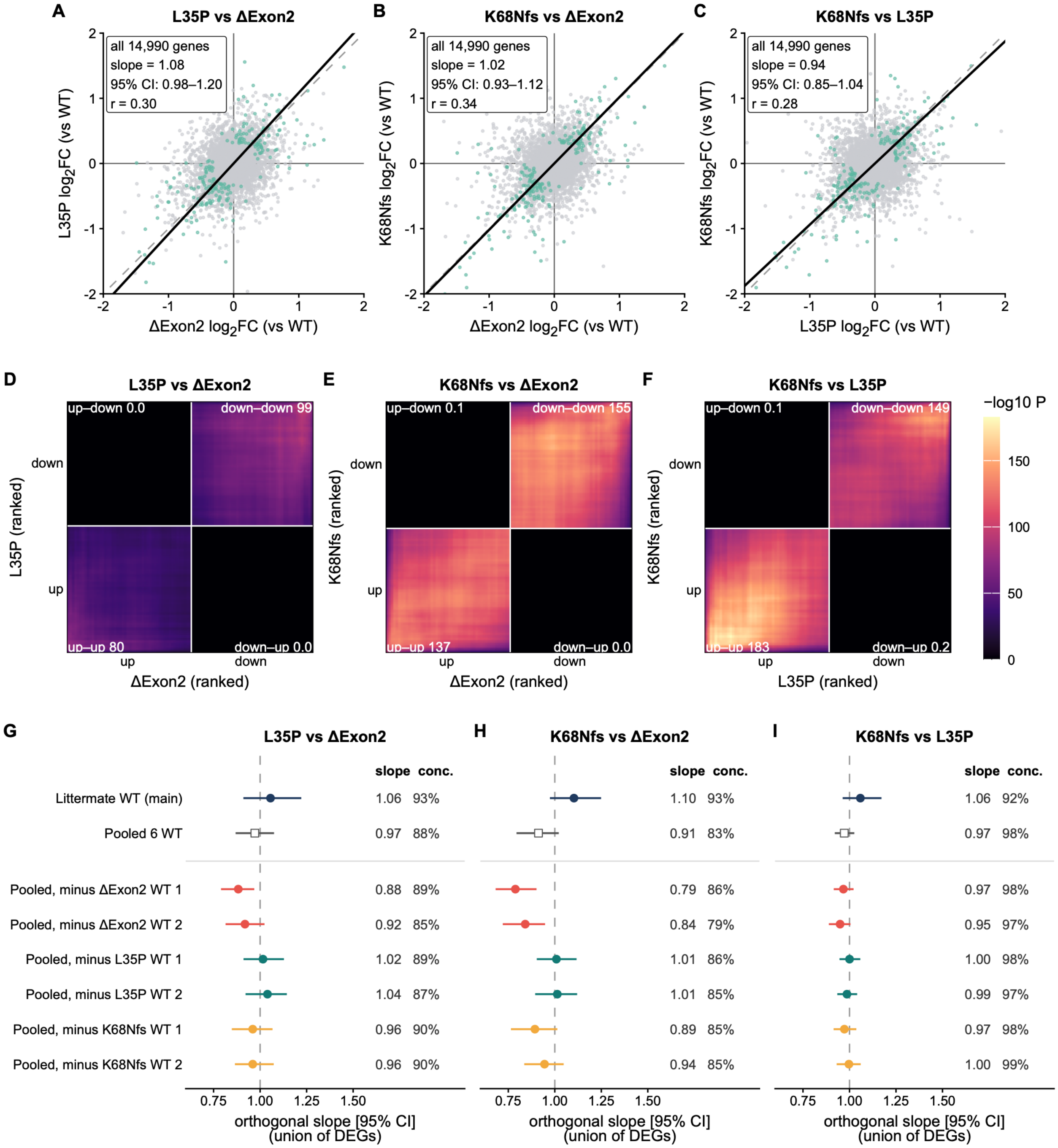


**Figure S6. Additional comparisons of cortical transcriptional changes across *Mef2c* variant mice**. **(A-C)** Pairwise comparisons of $log_2$ fold changes ($log_2$FC) relative to each line’s WT littermates for all 14,990 expressed genes: L35P$^{Het}$ vs ΔExon2$^{Het}$ (A), K68Nfs$^{Het}$ vs ΔExon2$^{Het}$ (B), and K68Nfs$^{Het}$ vs L35P$^{Het}$ (C). Genes differentially expressed in either line are shown in green. Solid lines show orthogonal regression fits, and dashed lines indicate a slope of 1. **(D-F)** Rank-rank hypergeometric overlap (RRHO2) maps for the same comparisons, with genes ranked by signed -log10 P values. **(G-I)** Comparison of orthogonal regression slopes from the main analysis using line-matched WT littermates (as in Figure 5B-D), pooled WT controls, and analyses omitting one WT mouse at a time. Dashed lines indicate a slope of 1.

*DEGs were assessed using limma-trend with SV1 and SV2 as covariates and Benjamini-Hochberg FDR correction. DEGs were defined as FDR < 0.05 and* $|log_2FC| > 0.3$.

**Table S1. Statistical analyses (Figures 1-5 and S3, S5, S6)**

Provided as a separate Excel file (Table_S1_Statistical_Analyses.xlsx).

**Table S2. Differential expression results (Figures 5 and S6)**

Provided as a separate Excel file (Table_S2_Differential_Expression.xlsx).

### Supplemental Methods

**Generation of *Mef2c* Knock-In Mouse Lines:** $Mef2c^{+/L35P}$ and $Mef2c^{+/K68Nfs}$ mice were generated by the MUSC Transgenic and Genome Editing Core using CRISPR/Cas-mediated genome editing on a C57BL/6J background. The patient-associated variants were introduced into the targeted coding region of mouse Mef2c (genomic exon 4 in the design records; see Figure S4 for allele schematics). For L35P (human c.104T>C), the corresponding mouse CTG leucine codon was changed to CCG, encoding proline. Because the guide sites did not immediately flank the desired substitution, two guide RNAs were designed on either side of the region, and an approximately 82-bp segment was replaced using an ssODN donor with the desired substitution and additional synonymous changes to facilitate editing and limit re-cutting. For K68Nfs (human c.204_208delGTACA), the donor was designed to reproduce the patient-associated frameshift product, accounting for nucleotide differences between human and mouse sequences downstream of codon 68. Cas9, guide RNAs, and donor oligonucleotides were introduced into fertilized C57BL/6J zygotes; embryos were transferred to pseudopregnant recipient mice. Founders were screened by PCR of the targeted region and Sanger sequencing, and sequence-confirmed founders were used to establish the respective lines. The recorded guide and donor sequences are listed below.

#### Guide RNA target sequences (20-nt guide followed by PAM)

sgRNA1: GAAATTTGGATTGATGAAGA   PAM: AGG

sgRNA2: CCATGTCAGTGCTGGCGTAC   PAM: TGG

#### *Mef2c* L35P ssODN donor (5′ to 3′; lowercase indicates nucleotides altered relative to the wild-type mouse sequence)

CTTTAAAAAGGTGTTCTTCTTCCAGGTGACTTTTACGAAGAGGAAATTTGGATTGATGAAGAAaGC
TTAcGAGCcGtctGTGCTcTGCGAtTGTGAaATTGCcCTtATCATaTTCAACAGCACtAAtAAGCTcTTtCA
GTACGCCAGCACTGACATGGATAAGGTGTTGCTCAAGTACACCGAGTACAACGAG

#### *Mef2c* K68Nfs ssODN donor

CACTGATCATCTTCAACAGCACCAACAAGCTGTTCCAGTACGCCAGCACTGACATGGAcAAaGTGc
ttCTCAAtgGAGTtCAgaGAGCtGCttGAGAGCCtGACAAACTCAGACATTGTGGAGGTGAGCAAGCAC
ACTATGAGCTTTCTGCTGTGGGCCCAATAC

***MEF2C* Expression Constructs and N2a Cell Transfection:** Human MEF2C cDNA (NM_002397.5) was used to generate WT and patient-associated L35P and K68Nfs expression constructs, along with the ΔExon2 comparator. Synthetic fragments were obtained from Genewiz in pUCIDT.AMP, with HindIII and NotI flanking sites, and subcloned into the CMV-driven pA1T7a vector, which bicistronically expresses EGFP. Constructs encoded a C-terminal hemagglutinin (HA) tag, which was inserted immediately before the premature stop codon in K68Nfs, while an additional WT MEF2C construct carried a C-terminal 3×FLAG tag to allow selective detection of WT protein in co-expression studies. Cloned sequences were verified by sequencing. Mouse Neuro-2a (N2a) cells were plated at approximately 100,000 cells per well in 12-well plates and transfected the next day with 1 or 2 µg total plasmid DNA per well using Lipofectamine LTX (Invitrogen, A12621). Total DNA was kept constant between co-transfection conditions by supplementing with empty vector. Cells were collected approximately 48 h after transfection for the assays described below.

**Electrophoretic Mobility Shift Assay (EMSA):** DNA binding was assessed as previously described[1], with modifications. N2a cells expressing WT or variant MEF2C constructs, alone or in combination, were lysed 48 h after transfection in non-denaturing buffer containing 20 mM Tris-HCl (pH 8.0), 100 mM NaCl, 1 mM EDTA, 1 mM Na3VO4, 10 mM NaF, 0.5% (v/v) Igepal CA-630, and 1× Complete protease inhibitor cocktail (Roche). Lysate protein concentrations were determined using the DC protein assay (Bio-Rad). Ten micrograms of protein were incubated with Odyssey EMSA kit components (LI-COR, 829-07910), including binding buffer, DTT/Tween-20, poly(dI-dC), and 50 nM IRDye 700-labeled MEF2 response element (MRE) probe for 60 min at approximately 23°C. Binding reactions were resolved on a 4% non-denaturing polyacrylamide gel in buffer containing 50 mM Tris-HCl (pH 7.5), 380 mM glycine, and 2 mM EDTA. Gels were imaged using an Odyssey M (LI-COR), and shifted-probe fluorescence was quantified using Fiji.

**MEF2-Dependent Reporter Assay:** N2a cells were transfected with a 3×MRE-mCherry reporter together with HA-tagged or 3×FLAG-tagged WT MEF2C and, where indicated, HA-tagged ΔExon2, L35P, or K68Nfs constructs. In co-expression experiments, mutant and WT plasmids were tested at 1:1 or 3:1 ratios, as specified in the figure legends, while the total transfected DNA amount was maintained with empty vector. Cells were harvested approximately 48 h after transfection and mCherry abundance was measured by immunoblotting. FLAG-tagged WT MEF2C and HA-tagged proteins were assessed in parallel as appropriate. Relative reporter abundance was quantified using Fiji and normalized as specified for each figure.

**Immunoblotting:** Transfected N2a cells were washed with ice-cold Dulbecco’s PBS (Thermo Fisher Scientific, 14-040-133) and lysed directly in 2× Laemmli sample buffer (Thermo Fisher Scientific, J60015 AD). Samples were sonicated and boiled for 10 min. For cortical protein analyses, brains from adult mice (8-12 weeks old) were dissected into approximately 1-mm coronal sections, and cortical tissue (somatosensory and motor) was rapidly collected and frozen. Tissue was sonicated on ice in buffer containing 1% (w/v) SDS, 300 mM sucrose, 10 mM NaF, 50 mM HEPES, and 1× EDTA-free protease inhibitor cocktail (Roche). Samples were boiled for 10 min, centrifuged for 10 min, and quantified using the Bio-Rad DC protein assay (5000116). Twenty micrograms of cortical lysate protein were resolved on 4-15% TGX gradient gels (Bio-Rad, 5678085) and transferred to PVDF membranes using a Trans-Blot Turbo transfer system (Bio-Rad). Membranes were blocked in Intercept blocking buffer (LI-COR, 927-70001), incubated with primary antibodies overnight at 4°C, washed in TBST, and incubated with infrared fluorescent secondary antibodies. For cortical MEF2C blots, primary antibodies included rabbit anti-MEF2A/MEF2C (Abcam, ab197070; 1:1,000) and mouse anti-GAPDH (Invitrogen, MA1-16757; 1:1,500). For transfected-cell assays, antibodies included mouse anti-FLAG (Sigma-Aldrich, F1804; 1:1,000), rabbit anti-HA (Sigma-Aldrich, H3663; 1:1,000), and rabbit anti-mCherry (Abcam, ab167453; 1:1,000), as appropriate. Infrared secondaries included goat anti-rabbit 800CW (LI-COR, 926-32211) and goat anti-mouse 680RD (LI-COR, 926-68070), each used at approximately 1:20,000 where indicated. Blots were imaged on an Odyssey M system (LI-COR), and band intensities were quantified in Fiji.

**Co-Immunoprecipitation:** N2a cells co-expressing 3×FLAG-tagged WT MEF2C and HA-tagged WT or mutant MEF2C were washed in ice-cold PBS and collected in cold modified RIPA buffer containing 50 mM Tris-HCl (pH 6.8), 150 mM NaCl, 1% (v/v) Triton X-100, 0.1% (w/v) SDS, 0.5% (w/v) sodium deoxycholate, 10 mM NaF, 0.1 mM Na3VO4, and 1× EDTA-free protease inhibitor cocktail. Lysates were sonicated for approximately 10 s on ice and cleared by centrifugation for 10 min at 4°C. An aliquot corresponding to 5% of the supernatant was reserved as input. Remaining lysates were incubated with anti-FLAG M2 agarose beads (Sigma-Aldrich/Millipore, F2426) for 2 h at 4°C with rotation. Beads were washed in lysis buffer, and bound proteins were eluted by incubation with 2× Laemmli buffer at 85°C for 10 min. Input and immunoprecipitated fractions were analyzed by anti-FLAG and anti-HA immunoblotting.

**Immunohistochemistry and Fluorescence Quantification:** Brains were collected after rapid decapitation under approved animal procedures, rinsed in ice-cold PBS, and immersion-fixed overnight in 4% (w/v) paraformaldehyde at 4°C. Samples were cryoprotected in 30% (w/v) sucrose and sectioned at 40 μm on a cold microtome. Sections were stored in PBS containing 0.02% sodium azide. Free-floating sections were blocked for at least 1 h in PBS containing 3% bovine serum albumin, 3% normal donkey serum, 3% normal goat serum, 0.3% Triton X-100, and 0.3% Tween-20. Sections were incubated overnight at 4°C with rabbit anti-MEF2C antibody (Abcam, ab211493; 1:1,000), washed with PBS, and incubated with the appropriate fluorescent secondary antibody. Sections were counterstained with Hoechst 33342 (Invitrogen, H-3570; 1:5,000), mounted with ProLong Gold medium, and imaged using a Leica STELLARIS 5 confocal microscope. Mean MEF2C fluorescence intensity per nucleus in prefrontal and somatosensory cortex was quantified using Imaris v10.2.0 with matched acquisition and analysis settings across genotypes.

**Mouse Behavioral Testing:** Male and female mice were tested at 8-12 weeks of age. Mice were habituated to transport and handling for at least 3 d before behavioral experiments and allowed approximately 1 h to acclimate after transport on each test day. All behavioral testing was conducted during the dark (active) phase; experimenters were blinded to genotype, and each mutant line was compared with its WT littermates tested on the same day. The assay-specific illumination and recording conditions are described below.

**Elevated Plus Maze (120 lux):** Mice were placed in the center of the elevated plus maze facing a closed arm under white-light illumination of approximately 120 lux. Activity was recorded for 5 min using ANY-maze software (Stoelting) with center-point tracking. Total distance traveled and time spent in the open and closed arms were quantified.

**Open Field (30 lux):** Mice were introduced at the periphery of an open-field arena under dim white-light illumination of approximately 30 lux. Behavior was recorded for 10 min using ANY-maze software. Total distance traveled and time spent in the center and peripheral regions were quantified.

**Infrared Locomotor Chamber (dark):** Mice were placed in infrared photobeam activity chambers (Med Associates) and monitored for 60 min in darkness without white-light illumination. Photobeam interruptions were used to quantify horizontal locomotor activity and vertical activity, including jumping, as specified in the figure legends.

#### Bulk RNA sequencing

##### RNA isolation and sequencing

Cortical tissue (somatosensory and motor) was collected from adult male $\Delta Exon2^{Het}$ (n=4), $L35P^{Het}$ (n=3), and $K68Nfs^{Het}$ (n=4) mice and two WT littermates per line (17 samples total). Total RNA was isolated using the miRNeasy Mini Kit (Qiagen). Poly(A)-selected libraries were prepared and sequenced by Genewiz (Azenta Life Sciences) on an Illumina platform using 2 × 150 bp paired-end reads, yielding 24-31 million read pairs per sample. Read quality was assessed with FastQC and

MultiQC. Reads were aligned to the mouse reference genome (mm39) using STAR, with a median of 76% of read pairs mapping uniquely (range 69-78%), and gene-level counts were generated with featureCounts v2.0.4 against the GENCODE vM37 annotation (-p --countReadPairs -O -t gene -g gene_name), with fragments assigned to all overlapping features; a median of 73% of read pairs was assigned to genes (range 66-75%). Protein-coding genes with at least 0.5 counts per million in all samples of at least one genotype × line group were retained (14,990 genes). Counts were TMM-normalized and converted to $\log_2$ counts per million in edgeR with a prior count of 2.

#### Differential expression and principal component analysis

Differential expression was assessed using limma-trend in R v4.6.1, with the six genotype × line groups and two surrogate variables (SV1 and SV2), estimated by the two-step method in the sva package[2,3], included in the model. Each mutant line was compared with its respective WT littermates. P values were adjusted using the Benjamini-Hochberg method, and genes with FDR $< 0.05$ and $|\log_2 FC| > 0.3$ were considered differentially expressed. For principal component analysis, the effects of SV1 and SV2 were removed with the limma removeBatchEffect function while retaining the genotype × line groups. PCA was performed on the adjusted $\log_2$ counts per million. Ellipses in Figure 5A represent two standard deviations around each group mean.

#### Transcriptional comparisons and sensitivity analyses

For each pairwise comparison, the union of differentially expressed genes in either genotype was used to compare $\log_2$ fold changes. Directional concordance was calculated as the percentage of genes changing in the same direction, and orthogonal regression[4,5] was used to compare the magnitude of these changes. The 95% confidence intervals for regression slopes were estimated from 1,000 bootstrap resamples of genes using a fixed seed. Pearson correlation coefficients were also calculated. These analyses were repeated using all 14,990 expressed genes and with all six WT littermates pooled as a common reference, and the pooled analysis was repeated leaving out each WT sample in turn. Threshold-free transcriptional overlap was assessed using RRHO2, with genes ranked by signed $-\log_{10}$ P values and a one-sided hypergeometric test applied with a step size of 150 genes. Genes whose fold change differed between mutant lines were tested directly using limma interaction contrasts with Benjamini-Hochberg correction.
